# Functionalized graphene affinity grids enable capture of molecules at picomolar concentrations and reduce beam-induced motion

**DOI:** 10.64898/2026.12.15.774301

**Authors:** Hanbin Jeong, Ravindra K. Gupta, Craig Yoshioka, Maggie He, Eric Gouaux

## Abstract

Grid preparation for single-particle cryo-EM analysis is a crucial aspect of the experimental workflow yet remains a bottleneck that has undergone relatively little evolution since the development of the original methods of grid-blotting and rapid vitrification. During the typical grid-blotting process, most of the sample is lost via absorption to the filter paper and, upon formation of the thin aqueous film across the grid holes, the sample may denature or adopt preferred orientations. Here we describe chemically modified, monolayer graphene grids designed to bind target molecules via a high affinity interaction, thus enabling the capture of targets in dilute solution and minimizing loss via blotting. The capture mechanism restrains target molecules near the graphene surface, minimizing their exposure to the air-water interface and reducing the likelihood of denaturation. In addition, the graphene affinity grid reduces electron beam-induced motion. Taken together, we describe a chemically versatile affinity grid that enables the capture of target molecules at picomolar concentrations and yields high-resolution, single-particle reconstructions.

**Impact Statement:** Monolayer graphene affinity grids enable the capture of target molecules at sub-nanomolar concentrations, retain the molecule distal from the air-water interface, and minimize beam-induced motion, allowing for high-resolution cryo-EM studies of low abundance macromolecules.

## Introduction

Single-particle cryogenic electron microscopy (cryo-EM) has fundamentally transformed the field of structural biology by enabling the determination of macromolecular structures at near-atomic resolution.^1–3^ Despite remarkable advances in microscope instrumentation, electron detectors, and image processing algorithms, sample preparation remains a bottleneck in cryo-EM structural analysis.^4–6^ In conventional cryo-EM specimen preparation, blotting removes excess liquid sample, leaving behind an ultra-thin liquid film, typically less than 100 nm thick, suspended across the holes of an electron microscopy (EM) grid.^7^ Within this confined liquid layer, biomolecules may diffuse to the air-water interface (AWI) prior to vitrification,^8^ where they may undergo denaturation, aggregation, complex dissociation, or adopt preferred orientations that compromise high-resolution structural analysis.^9–11^ In addition, conventional sample application as practiced with blotting and plunge freezing, generally require high protein concentrations (∼10 mM) and such high concentration requirements can be difficult to obtain, especially for low-abundance biomacromolecules.^9,12^

To mitigate the detrimental effects of the target molecule partitioning to the AWI, and to enable structural analysis of low-abundance biomolecules, affinity-grid strategies have emerged as a promising approach for cryo-EM specimen preparation.^13^ By modifying EM grids with affinity layers that selectively capture and concentrate target biomolecules, these platforms increase the number of particles on the grid hole areas while minimizing adsorption to the AWI, thereby improving particle integrity, orientation distribution, and vitrification quality. Over the past decade, several affinity-grid platforms have been developed. Grids with a ca. 2 nm continuous amorphous carbon film, typically rendered hydrophilic by glow discharge, have been widely used for cryo-EM specimen preparation.^12,14–16^ However, the carbon layer gives rise to substantial electron scattering, increases beam-induced motion, and reduces image contrast.^17,18^ Functionalized lipid monolayers bearing affinity ligands have enabled the structural determination of several protein complexes by specifically enriching target proteins on the grid surface yet are not suitable for use with detergent-solubilized membrane proteins.^19–22^ Likewise, two-dimensional streptavidin crystals have been successfully employed to immobilize biotinylated macromolecules for cryo-EM analysis yet the preparation of the 2D crystals is technically challenging.^23–26^ Although these affinity supports effectively capture proteins, both introduce additional electron scattering that degrades image quality, while the periodic lattice of streptavidin crystals must be computationally removed in Fourier space prior to image processing.

Graphene has recently emerged as an attractive alternative support film because it combines exceptional mechanical strength with atomic thickness.^27,28^ As a single layer of sp2-hybridized carbon atoms, graphene is essentially transparent to 300 keV electrons and therefore gives rise to negligible background. Its high electrical conductivity and mechanical stability further minimize surface charging and beam-induced motion during electron irradiation, improving image quality.^29–31^ Moreover, large-area monolayer graphene produced by chemical vapor deposition (CVD) can be transferred onto holey EM grids to form continuous support films spanning the entire grid. Despite these exceptional properties, pristine graphene is hydrophobic and exhibits poor interaction with biomolecules. To improve protein adsorption, graphene has been rendered hydrophilic through plasma treatment,^32–34^ UV/ozone treatment,^35^ mild glow discharge^36^ or covalent functionalization with charged chemical groups that promote nonspecific interactions.^37^ More recently, strategies have been developed to introduce specific affinity ligands for His-tagged, Avi-tagged, and ALFA-tagged target molecules.^38–40^ However, these methods generally require multiple chemical modification steps, including the use of plasma treatment or chemical oxidants to generate oxygenated species on graphene, activation of surface carboxylic groups by 1-ethyl-3-(3-dimethylaminopropyl)carbodiimide (EDC), formation of *N*-hydroxysuccinimide (NHS) ester, and finally coupling with amine-containing affinity molecules. The resulting graphene layer is therefore a poorly defined surface due to multiple successive chemical reactions. Graphene oxide has also been explored as an affinity support because its abundant oxygen-containing functionalities allow subsequent chemical modification, and graphene oxide-coated grids have facilitated the structural determination of multiple macromolecular complexes.^39,41–45^ Nevertheless, graphene oxide is an electrically insulating material, and producing continuous monolayer graphene films over EM grids is technically challenging and requires careful optimization of graphene oxide concentration and deposition conditions.^46^ Furthermore, the harsh oxidation processes used to generate graphene oxide extensively disrupt the graphene lattice, result in a heterogeneous distribution of oxygenated functional groups, and yield surfaces with poorly defined chemical compositions.^47–49^

Here, we report a chemically defined affinity-grid platform based on large-area monolayer graphene covalently functionalized with tetrazine (TZ) groups. The TZ ligation is a biorthogonal reaction between a TZ and a strained alkene, such as trans-cyclooctene (TCO), that proceeds exceptionally rapidly in various organic and aqueous media, at very low concentrations.^50–52^ We previously demonstrated that pristine graphene can be directly functionalized with TZ groups in a single step through diazonium chemistry without the need for harsh oxidative activation.^53^ This biorthogonal interface enables rapid and highly selective conjugation of TCO-modified biomolecules through inverse electron-demand Diels–Alder reaction, providing a modular platform for immobilizing a wide range of affinity molecules such as nanobodies, antibodies, peptides, and proteins. In this work, we show that TZ-graphene supported on TEM grids serves as a robust affinity platform for the selective capture of target proteins at sub-nanomolar concentrations for high-resolution single-particle cryo-EM. Functionalization with TCO-modified EGFP nanobodies resulted in highly specific protein capture while maintaining minimal nonspecific adsorption and the exceptional imaging properties of monolayer graphene. Using this affinity-grid platform, we successfully captured EGFP-tagged apoferritin (EGFP-apoFtn) and β-galactosidase (EGFP-β-galactosidase) from sub-nanomolar concentration samples and reconstructed near-atomic-resolution cryo-EM structures of both proteins. These results establish TZ-functionalized monolayer graphene as a versatile, chemically well-defined, and broadly applicable affinity platform for cryo-EM specimen preparation and structural analysis of biomacromolecules.

## Results

### Functionalization and characterization of graphene EM grid

Graphene-coated EM grids were prepared by transferring monolayer graphene onto the surface of Quantifoil holey carbon film grids (see Methods). Subsequent functionalization of the monolayer graphene grids with TZ moieties was achieved via reaction with a solution of dipyridyl TZ diazonium salt **1** in dimethyl sulfoxide (DMSO) (Figures S1a and b, see Methods). Successful covalent functionalization of graphene was confirmed by Raman spectroscopy. While the Raman of graphene on an EM grid shows distinct highly symmetric 2D peak and G peak centered at 2640 cm^−1^ and 1587 cm^−1^, respectively, the covalently modified graphene shows a 2D band with reduced intensity and the appearance of several defect bands, including a strong D band at 1328 cm^−1^, a D’ band at 1616 cm^−1^, and a D+G band at 2914 cm^−1^ (Figures S1c and S3). The presence of N 1*s* and S 2*p* signals in the X-ray photoelectron spectroscopy (XPS) further confirms the attachment of dipyridyl TZ groups to the graphene (Figures S1f and g). Extensive graphene grid coverage and cleanliness were verified by transmission electron microscopy (TEM) (Figures S1d-e and S2). The wettability of graphene-coated EM grids was also measured. While unmodified graphene grids show a water contact angle of 73.3°± 1.4 (Figure S1h), introduction of the TZ moieties reduces the water contact angle to 59.4°± 4.3, indicating that covalent functionalization increases the hydrophilicity of graphene.

### TZ-graphene grids specifically capture EGFP-apoFtn via a GFP nanobody

To determine whether chemically functionalized EM grids were compatible with cryo-EM, we first performed a series of control experiments to evaluate grid quality, background signal, and nonspecific protein adsorption. TZ-graphene grids were incubated with buffer alone and examined by cryo-EM (Figure 1A). The grids showed a clean background suitable for particle visualization. In addition, diffraction mode imaging from cryo-EM confirmed the presence of a graphene diffraction pattern, indicating that a substantial fraction of the graphene lattice remained intact after chemical functionalization and subsequent grid handling (Figure 1B).

**Figure 1.**
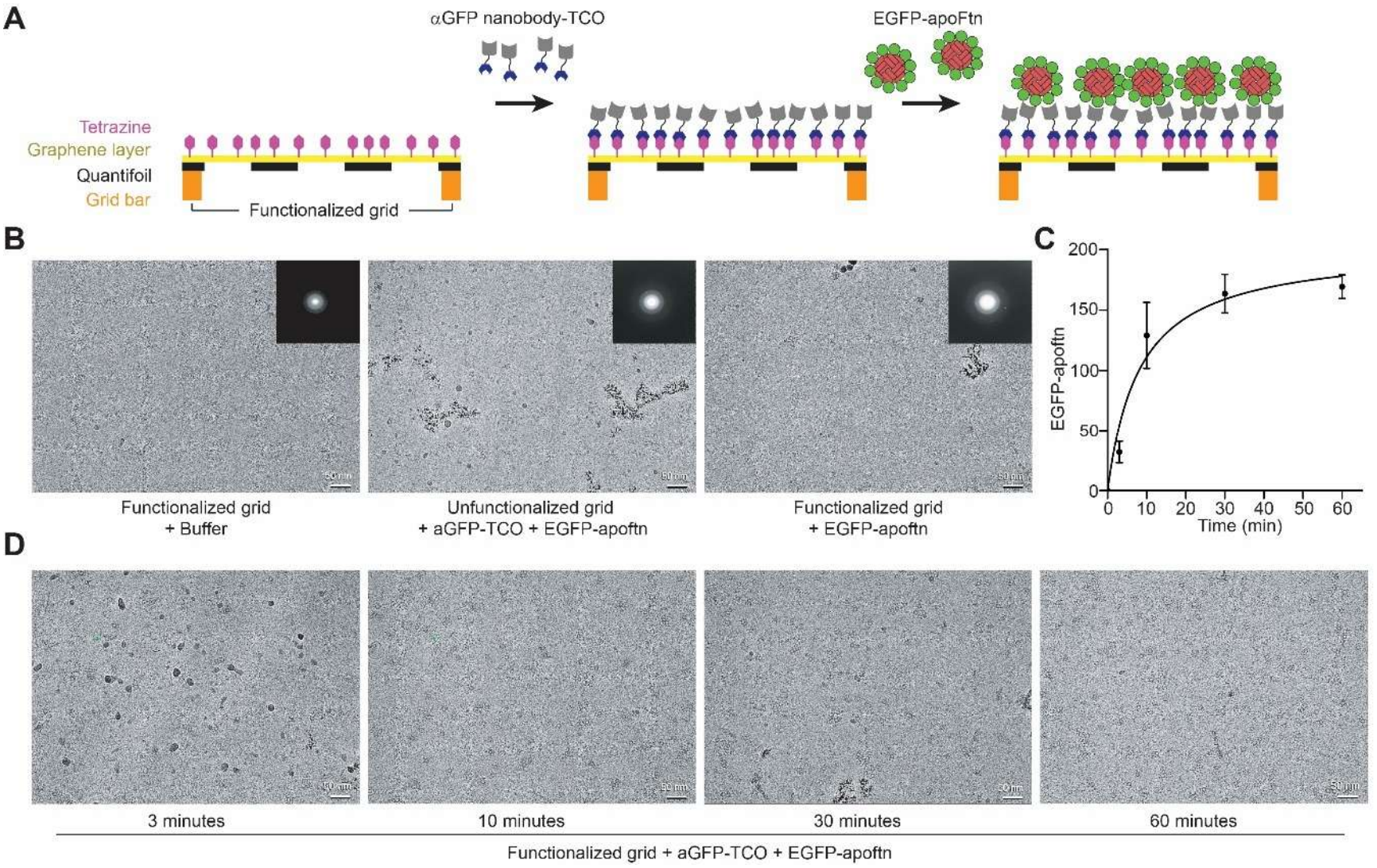
Capture of EGFP-apoFtn on TZ-graphene grids via TCO-conjugated aGFP nanobody. **(A)** Schematic representation of the affinity capture strategy. TZ-graphene grids were incubated with TCO-conjugated aGFP nanobody, which covalently links the nanobody to the TZ-graphene surface through TZ-TCO click chemistry. EGFP-apoFtn was subsequently captured through the interaction between EGFP and the immobilized aGFP nanobody. **(B)** Representative cryo-EM micrographs of control grids used to evaluate background adsorption and graphene integrity. Functionalized grid with buffer only, unfunctional graphene grid incubated with 200 nM TCO-aGFP nanobody and 2.5 nM EGFP-apoFtn, and functionalized grid incubated with 2.5 nM EGFP-apoFtn in the absence of TCO-aGFP nanobody. Inset images on the right upper corner show graphene diffraction patterns, confirming the presence of graphene (Scale bars, 50 nm). **(C)** Quantification of EGFP-apoFtn particles captured on the affinity grids as a function of incubation time. Data are shown as mean ± SD; n = 10 micrographs per condition from two independently prepared grids. **(D)** Representative cryo-EM micrographs showing time-dependent capture of 2.5 nM EGFP-apoFtn on functionalized grids pre-incubated with TCO-aGFP nanobody. Grids were incubated with EGFP-apoFtn for 3, 10, 30, or 60 minutes before vitrification (Scale bars, 50 nm).

We next tested whether the GFP specific affinity capturing strategy on cryo-EM grid by covalently conjugating an anti-GFP (aGFP) nanobody to TCO through maleimide reaction and immobilizing it on TZ-graphene grid was functional. EGFP-apoFtn were used as the target capture molecules (Figure 1A). As negative controls, EGFP-apoFtn was incubated either on unfunctionalized graphene grids or on functionalized grids without TCO-labeled anti-GFP nanobody (aGFP-TCO). In both cases, we determined EGFP-apoFtn did not measurably adsorb nonspecifically to either the graphene surface or to the chemically functionalized grid in the absence of the aGFP nanobody (Figure 1B).

In contrast, when EGFP-apoFtn was applied to functionalized grids preincubated with TCO-labeled aGFP nanobody, particles were readily detected on the grid surface (Figure 1D). The captured particles showed the expected morphology of apoferritin, supporting specific recruitment of EGFP-apoFtn through the aGFP nanobody interaction. We further examined the kinetics of particle capture by incubating EGFP-apoFtn on the functionalized grids for different periods of times. The number of captured EGFP-apoFtn particles increased with longer incubation times before reaching a plateau, demonstrating time-dependent enrichment on the affinity grid that approached saturation (Figure 1C). Taken together, these results show the TZ-graphene grid enables the specific, nanobody-mediated capture of EGFP-tagged protein with minimal nonspecific adsorption and thus is a promising grid platform for single-particle cryo-EM.

### Loading strategies enhance target enrichment of low concentration samples

An important application of affinity grids relates to capture of target molecules that are at very low concentrations or are available only in limited quantities. To evaluate the performance of our affinity grids under different loading conditions of target molecules, we compared three sample application strategies: a conventional sitting-drop method, a spin method, and a stir method in which the grid was incubated in a larger sample volume (Figure 2A). These methods were designed to test whether increasing sample exchange around the grid surface could improve the probability of target capture.

**Figure 2.**
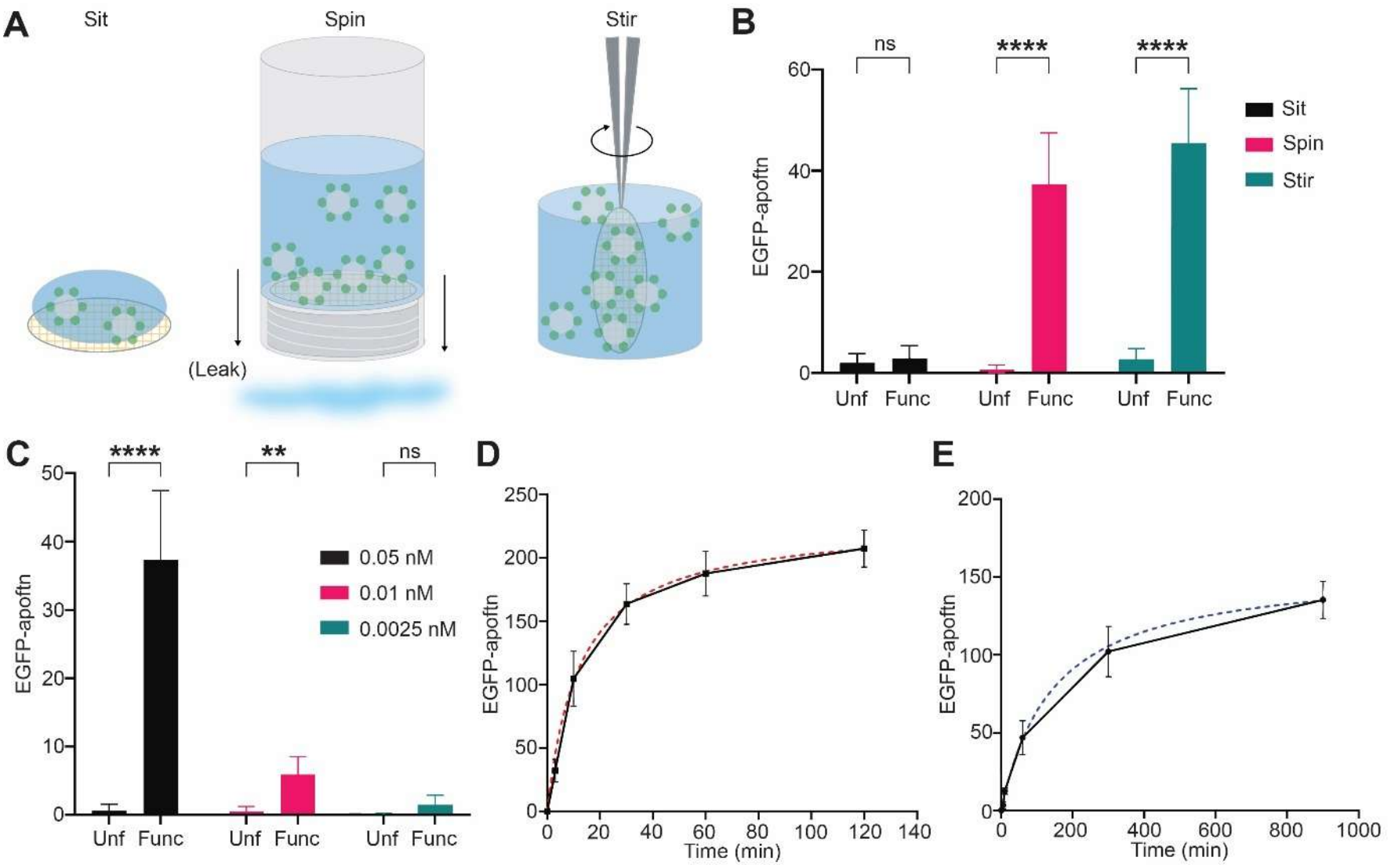
Comparison of sample application methods and performance evaluation of the affinity grid. **(A)** Schematic representation of three sample application methods used for affinity capture on TZ-graphene grids: sitting-drop (sit), spin, and stir. In the sitting-drop method, a small droplet of sample is placed directly on the grid after surface functionalization with TCO-conjugated aGFP nanobody. In the spin method, the grid is placed in a chamber containing a larger sample volume and exposed to the sample during centrifugation in a swing bucket rotor. In the stir method, the grid is immersed in the sample solution and incubated under gentle stirring to enhance transport of particles to the grid surface. **(B)** Quantification of EGFP-apoFtn captured using the sit, spin, and stir methods. For the sit method, 4 μL of 0.05 nM EGFP-apoFtn was applied to each grid, whereas 200 μL of 0.05 nM EGFP-apoFtn was used for the spin and stir methods. All samples were incubated for 1 hour. Unfunctionalized graphene grids treated with TCO-conjugated anti-GFP nanobody were used as controls. Unf, unfunctionalized grid; Func, functionalized grid. (n = 30 micrographs per condition from two independently prepared grids.) ns, not significant; **, p<0.01; ****, p<0.0001. **(C)** Concentration dependence of EGFP-apoFtn capture on affinity grids using the spin method. Functionalized or unfunctionalized grids were incubated with 200 μL of EGFP-apoFtn at the indicated concentrations for 1 hour. (n = 30 micrographs per condition from two independently prepared grids.) **(D)** Time course of EGFP-apoFtn capture using the sit method. Affinity grids were incubated with 4 μL of 2.5 nM EGFP-apoFtn for the indicated times before vitrification. Dashed lines indicate one-phase association fits. **(E)** Time course of EGFP-apoFtn capture using the stir method. Affinity grids were incubated with 200 μL of 0.05 nM EGFP-apoFtn for the indicated times before vitrification. Dashed lines indicate one-phase association fits.

When EGFP-apoFtn was applied at the same concentration and for the same incubation time, both the spin and stir methods resulted in substantially higher numbers of captured particles than the sitting-drop method. In contrast, unfunctionalized control grids showed minimal particle capture under the same conditions, confirming the increased particle density observed with the spin and the stir methods was dependent on the functionalized affinity surface rather than nonspecific adsorption (Figure 2B).

We next examined how efficiently the affinity grid could capture particles from progressively lower sample concentrations. EGFP-apoFtn was applied at 0.05, 0.01 and 0.0025 nM using the spin method. At 0.05 nM, robust particle capture was observed. Notably, EGFP-apoFtn particles were still directly detectable on cryo-EM grids at a concentration as low as 0.01 nM, demonstrating that the method enables capture of target molecules from extremely dilute samples. At 0.0025 nM, particle capture was markedly reduced and approached background levels (Figure 2C).

To further compare capture behavior as a function of incubation time and concentration, we performed time-course experiments using two conditions containing the same total amount of EGFP-apoFtn: 2.5 nM EGFP-apoFtn in a 4 μL for sitting drop, and 0.05 nM EGFP-apoFtn in a 200 μL volume for the stir method. In both cases, the number of captured particles increased over time and approached a plateau, consistent with time-dependent enrichment of EGFP-apoFtn on the affinity grid surface (Figures 2D and E). Despite the much lower sample concentration used in the stir method condition, prolonged incubation allowed substantial particle accumulation on the grid, indicating large-volume incubation can compensate for low concentration by increasing the total number of molecules available for capture.

Together, these results show affinity grids can be used with multiple sample-loading formats and are particularly effective when combined with spin or stir method with prolonged incubation. These approaches enhance target capture compared with the conventional sitting-drop method and enable grid preparation from low concentration samples that would otherwise be challenging to enrich directly.

### Evaluation of the affinity grid performance

To validate the performance of the affinity grids, we examined whether high-resolution cryo-EM reconstructions could be obtained from EGFP-apoFtn captured on the grid. Using our affinity grid platform, we obtained a 1.96 Å reconstruction of apoferritin (Figures 3A and S4a). As a control, EGFP-apoFtn was prepared on a conventional holey carbon grid, which resulted in a 1.86 A reconstruction (Figures S4b and S7a). These results demonstrate the affinity grid platform is compatible with near atomic resolution single-particle cryo-EM and produces data quality comparable to that obtained with conventional holey carbon grids.

**Figure 3.**
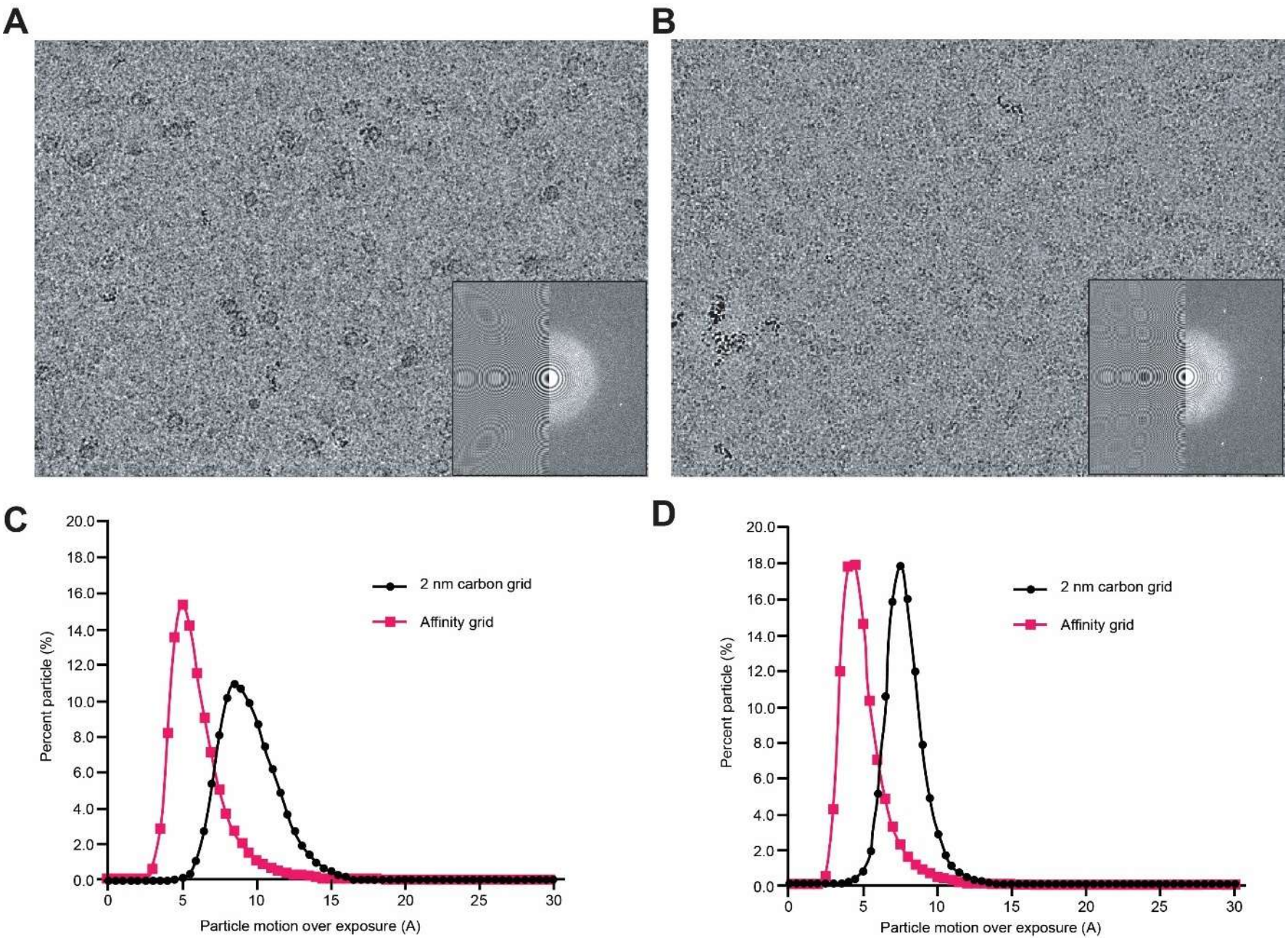
Cryo-EM analysis of EGFP-apoFtn and EGFP-β-galactosidase captured on aGFP nanobody coated affinity grids. **(A,B)** Representative cryo-EM micrographs of EGFP-apoFtn (A), and EGFP-β-galactosidase (B) captured on the affinity grid. The inset shows the corresponding Fourier transform/power spectrum, in which the graphene diffraction signal is visible. The reconstructed density maps and the Fourier shell correlation (FSC) curves are shown in Figures S4 and S5. **(C, D)** Distributions of beam-induced particle motion per exposure for EGFP-apoFtn (C) and EGFP-β-galactosidase (D) collected on affinity grids and conventional 2 nm amorphous carbon grids.

To investigate the performance of the affinity grids with a sample that has lower symmetry than apoFtn, we examined EGFP-β-galactosidase, a homotetrameric complex.^54^ On the affinity grid, EGFP-β-galactosidase particles showed a strongly preferred orientation, with many particles adopting a ‘top-down’ view. To overcome this orientation bias, we collected additional data with the grid tilted by 30°. Tilted data collection substantially improved the orientation distribution of the particles and enabled high-resolution reconstruction, yielding a final map at 2.17 Å resolution (Figures 3B and S5). In comparison, EGFP-β-galactosidase prepared on a holey carbon grid produced a 1.93 Å reconstruction (Figures S6 and S7b). These results indicate that although capturing particles with our nanobody-based affinity grid can introduce or enhance orientation bias for some samples, this limitation can be overcome by tilted data collection.

We also analyzed particle motion during data acquisition. For both EGFP-apoFtn and EGFP-β-galactosidase, particles on the affinity grid showed reduced particle motion relative to the holey carbon grid (Figures 3C and D). This suggests capture to the affinity grid, even with a flexible linker might restrain particle movement during imaging. If so, it follows that reduced particle motion may contribute to improved data quality. Together, these benchmarking experiments demonstrate the affinity grid platform supports high-resolution cryo-EM reconstruction for EGFP-tagged protein complexes, reduces beam-induced particle motion, and remains compatible with tilted data collection when preferred orientation is observed.

### Tomographic characterization reveals two-layered particle capture on the affinity grid

A key characteristic of an affinity grid is the spatial distribution of particles relative to the grid surface. Owing to the relatively short ‘linker’ between the grid surface and the anti-GFP nanobody, together with the high-affinity interaction between the anti-GFP nanobody and EGFP-β-galactosidase, we expected the EGFP-β-galactosidase particles to be selectively captured and concentrated near the graphene surface, thereby minimizing their exposure to the AWI (Figure 4A). As evidence, we next sought to visualize the spatial distribution of captured particles within the ice layer using tomography. In particular, with respect to the distance between particles and the graphene surface and the AWIs. Tilt series were acquired using a dose-symmetric scheme starting at 0° and covering an angular range from –60° to +60° with 3° increments. Tomograms were reconstructed using patch-tracking based alignment (Figure 4B). Particles were initially picked manually and subsequently picked using the deep learning based particle picker DeepETPicker,^55^ which was trained and refined using manually selected EGFP-β-galactosidase particles.

**Figure 4.**
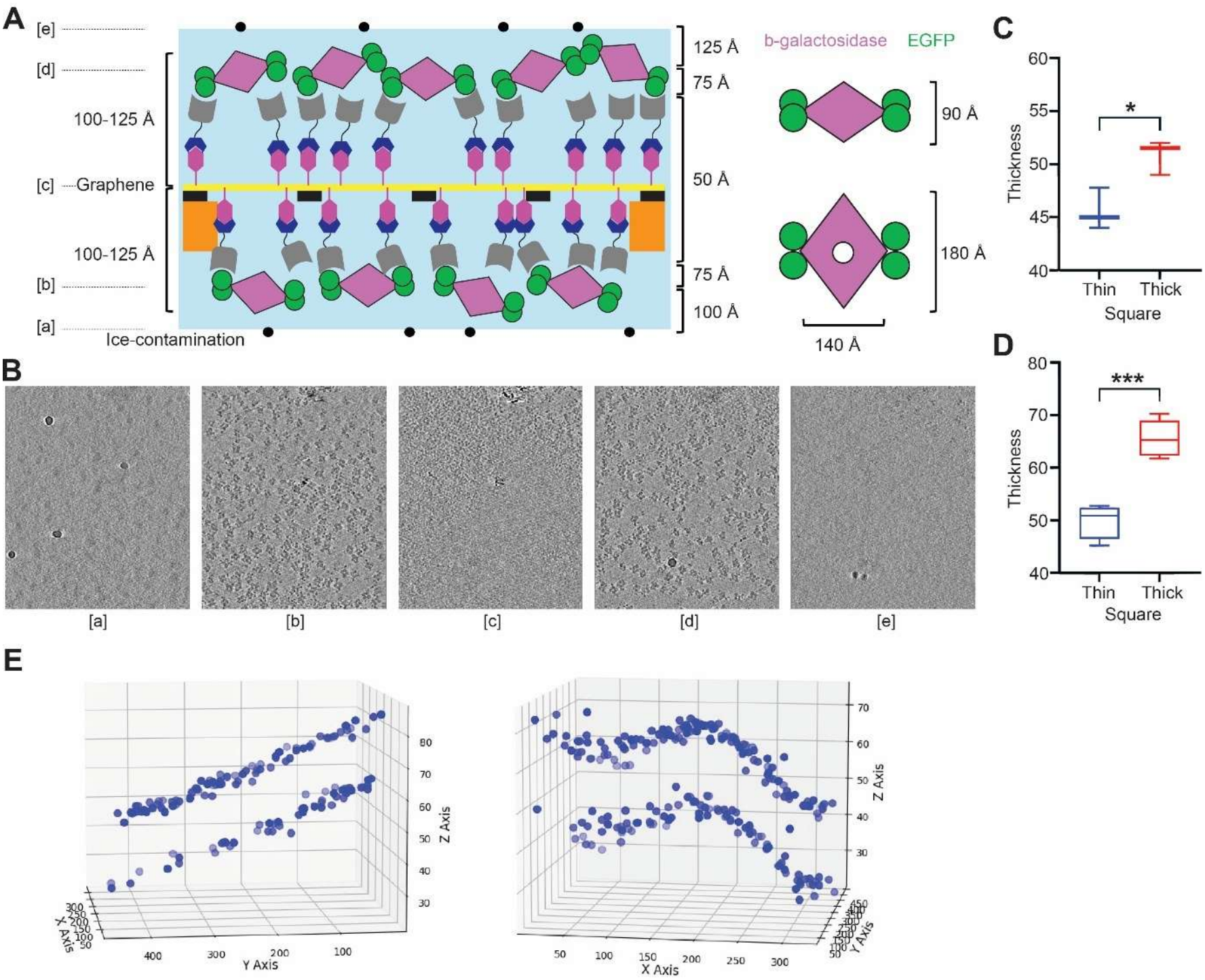
Tomographic analysis of EGFP-β-galactosidase captured on affinity grids. **(A)** Schematic representation of cryo-electron tomographic analysis of EGFP-β-galactosidase captured on affinity grids. EGFP-β-galactosidase particles can be captured on both faces of the TZ-graphene layer through immobilized aGFP nanobody. Surface-associated ice contaminants at the two AWIs were used as positional references to estimate local ice thickness. The approximate size of β-galactosidase is indicated. **(B)** Representative tomographic slices showing the spatial arrangement of EGFP-β-galactosidase relative to the graphene layer. From left to right, slices show ice contaminants near one AWI, EGFP-β-galactosidase particles captured on one side of the TZ-graphene layer, the TZ-graphene layer, EGFP-β-galactosidase particles captured on the opposite side, and ice contaminants near the opposite AWI. **(C, D)** Comparison of local ice thickness in thin and thick squares on affinity grids loaded with (C) EGFP-β-galactosidase or (D) EGFP-apoFtn. Ice thickness was measured from tomograms (n = 3 tomograms for EGFP-β-galactosidase, and n = 5 for EGFP-apoFtn). **(E)** 3D coordinates of picked EGFP-β-galactosidase particles from both sides of the graphene sheet. The particles formed two opposing layers that were locally parallel in some regions but wavy or curved in others, indicating the graphene supported particle layers are not perfectly planar.

Consistent with the preferred orientation behavior observed in the single-particle analysis, EGFP-β-galactosidase particles on the affinity grid predominantly adopted a top-down view orientation (Figure 4B, panel b and d). In this orientation, the central cavity of the β-galactosidase tetramer was clearly visible. We also observed additional dot-like densities surrounding the β-galactosidase particles, which likely correspond to EGFP molecules captured by the GFP nanobody, immobilized on the TZ-graphene surface.

Using the ice contamination on the vitrified sample surface as a fiducial reference, we estimated the ice thickness in the analyzed regions was approximately 45-50 nm. In addition, the ice thickness measured from tomogram in both thin and thick squares varied depending on whether EGFP-β-galactosidase or EGFP-apoFtn was captured (Figures 4C and D). Analysis of the particle coordinates revealed two major particle layers located on opposite sides of the graphene sheet. Depending on the local region, these particle layers appeared either relatively planar or slightly curved, suggesting the graphene support does not form an ideal flat plane on the grid and can exhibit local bending or deformation introduced during grid preparation and handling^56^ (Figure 4E). The apparent distance between the two particle layers was approximately 20 nm, although local variations in ice thickness and graphene curvature may contribute to the measured distance (Figures 5A and B).

**Figure 5.**
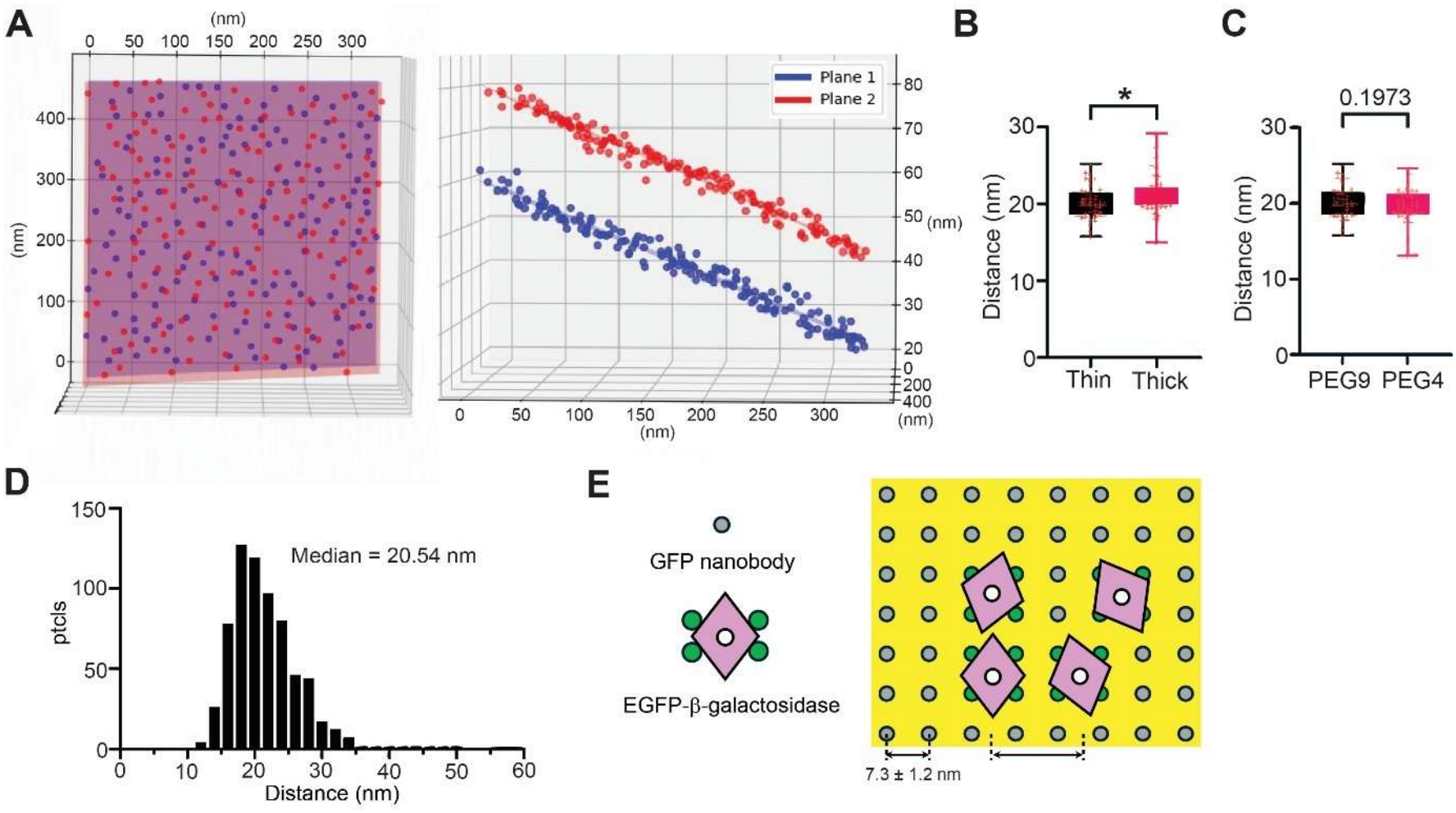
Analysis of surface properties and particle distribution on affinity grids. **(A)** Measurement of the distance between the two particle layers. Picked particles were assigned to two clusters corresponding to the two sides of the graphene layer, and the separation between the fitted particle layers was quantified. **(B)** Relationship between local ice thickness and the distance between the two particle layers measured from different grid squares on the same affinity grid. **(C)** Effect of the PEG linker length between TCO and the aGFP nanobody on the distance between the two particle layers. Changing the PEG linker length slightly altered the measured separation, but the difference was not statistically significant (n = 4 tomograms were used). **(D)** Nearest neighbor analysis of EGFP-β-galactosidase particles captured on affinity grids. The median center-to-center nearest neighbor distance was approximately 20.5 nm. **(E)** Schematic representation of putative captured EGFP-β-galactosidase on affinity grids.

### Surface properties of the affinity grid

Because EGFP-β-galactosidase particles were captured on both sides of the graphene layer, we next examined whether the length of the PEG linker connecting the aGFP-nanobody to the TCO group affects the separation between the two particle layers. Replacement of the PEG9 linker with a shorter PEG4 linker resulted in only a modest change in the inter-layer distance, and the difference was not statistically significant under the conditions tested (p=0.2) (Figure 5C). This result suggests that reducing the linker length by five PEG units is not sufficient to produce a clearly noticeable change in particle layer separation by cryo-ET, possibly because of linker flexibility, conformational heterogeneity of the captured EGFP tag, and the limited precision of distance measurements in tomograms.

We also measured the nearest-neighbor distance between EGFP-β-galactosidases particles within the same particle layer. The median distance between neighboring particles within the same layer was 20.5 nm (Figure 5D). This distance indicates particles are densely arranged on the affinity grid while remaining spatially separated. Based on the approximately 9.3 nm spacing between TZ groups (Figure S3), we estimated a theoretical interparticle distance of approximately 15 nm, assuming all four EGFP on the particle engage the aGFP-nanobody (Figure 5E). The observed median distance is reasonably consistent with this estimation.

Together these results are broadly consistent with a view that the binding of β-galactosidase via the PEG9-aGFP-nanobody linker is somewhat geometrically constrained: the graphene to protein layer being ∼10 nm does not leave much room to fit the full mass of the linking PEG9 + nanobody + EGFP between the graphene surface and the rest of β-galactosidase. This would be directionally consistent with the observed EGFP densities around many of the particles, the inference that many of these are binding the surface per-particle, the preferred orientation of the β-galactosidase particles, and the inability to visualize a difference between PEG9 and PEG4. Also, while the tomogram ice thicknesses we observed (40-50 nm) do not leave an irrefutable gap between the β-galactosidase layer and the AWI, if we add up our distances: 10 nm graphene to particle gap + 7.5 nm particle span (our broad-side preferred orientation) that leaves 3.5-13.5 nm of possible gap between the particles and the AWI.

### Affinity grid can selectively capture the sample from a crude lysate

An advantage of the affinity grid is its ability to selectively capture and enrich a target protein directly on the cryo-EM grid. Before testing this capability, we first compared the capture efficiency of affinity grids and 2-nm amorphous carbon grids under defined buffer conditions. When purified EGFP-apoFtn was applied at 2.5 nM, affinity grids captured approximately two-fold more particles than 2 nm amorphous carbon grids, indicating the affinity grid provides enhanced target capture relative to the conventional carbon support grid (Figure 6A).

**Figure 6.**
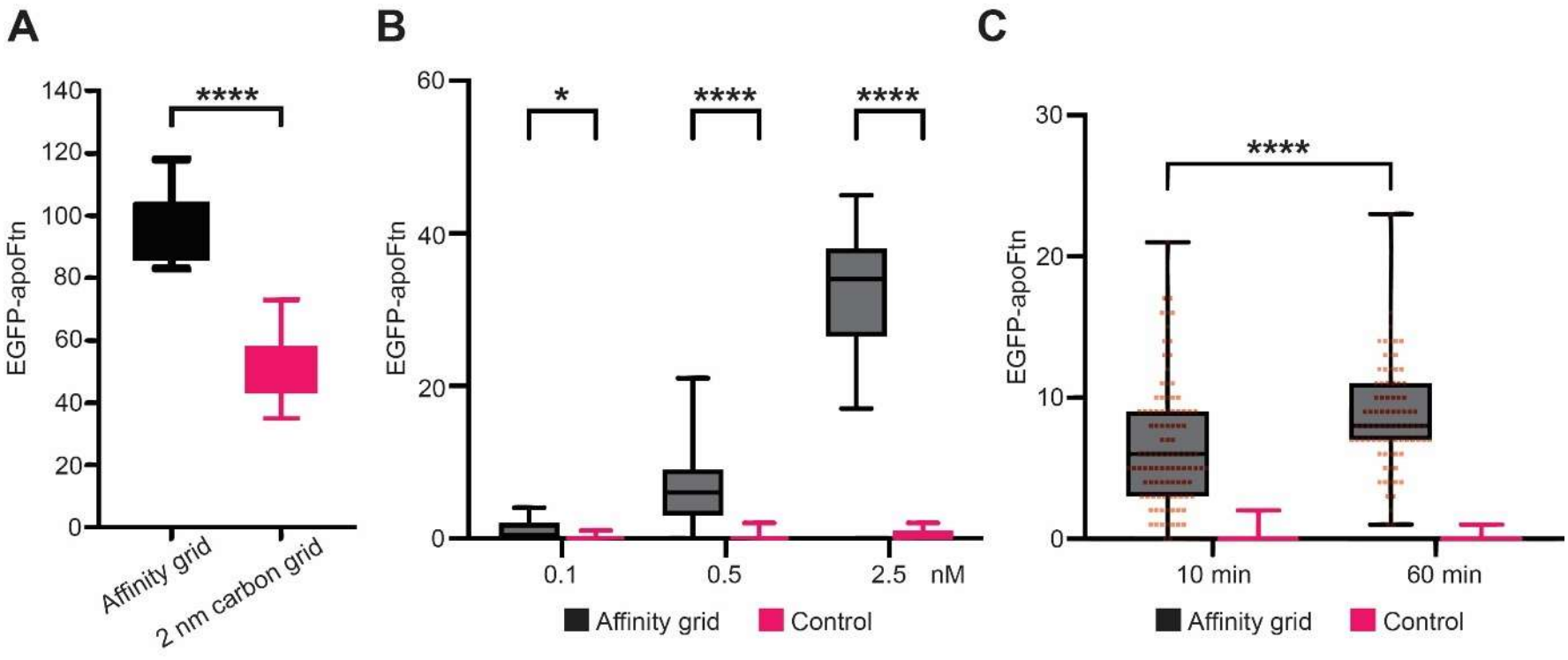
Selective enrichment of EGFP-apoFtn from crude cell lysate using affinity grids. **(A)** Comparison of EGFP-apoFtn capture on aGFP nanobody coated affinity grids and 2 nm amorphous carbon grids at 2.5 nM. EGFP-apoFtn was incubated 10 minutes using sitting-drop method. **(B)** Concentration dependent capture of EGFP-apoFtn from crude cell lysate. Crude cell lysate containing the indicated concentrations of EGFP-apoFtn (0.1, 0.5, and 2.5 nM) was applied to affinity grids, and captured particles were quantified. EGFP-apoFtn was detectable at concentrations as low as 0.1 nM. **(C)** Time dependent enrichment of EGFP-apoFtn from crude cell lysate using the stir method. Crude cell lysate containing 0.5 nM EGFP-apoFtn was incubated with affinity grids for 10 minutes sitting-drop incubation, or 60 minutes stir method before vitrification and quantification. Longer incubation increased EGFP-apoFtn capture from crude lysate. Data are shown as mean ± SD; n = 30 micrographs per condition from two independently prepared grids.

We next evaluated whether this enrichment could be maintained in crude lysate. To this end, detergent solubilized HEK cell lysate was supplemented with defined concentrations of EGFP-apoFtn and applied to either affinity grids or TCO-control grids, prepared by treating TZ-graphene grid with TCO-PEG9-maleimide and cysteine without the aGFP nanobody. In the presence of lysate, EGFP-apoFtn particles were barely detectable on TCO-control grids across the tested concentration range, whereas affinity grids with the aGFP nanobody retained detectable particle capture. Significant enrichment was observed down to 0.1 nM EGFP-apoFtn, indicating the affinity grid system can selectively capture the target protein from a crude lysate background (Figure 6B).

Finally, we examined whether increasing the incubation time using stir method further improved target enrichment from lysate. Compared with a 10-minute sitting-drop incubation, a 60-minute stir incubation significantly increased the number of captured EGFP-apoFtn particles (Figure 6C). However, the magnitude of the increase was modest, suggesting target capture in crude lysate occurs rapidly and approaches a plateau under the tested conditions.

## Discussion

We developed a graphene-based functionalized affinity grid that enables selective capture of target proteins directly on cryo-EM grids. The platform efficiently enriched dilute protein samples while maintaining high-resolution structural information for single-particle analysis. Importantly, selective capture was preserved even in detergent-solubilized crude HEK cell lysates, demonstrating compatibility with complex biological samples. These findings address one of the challenges in cryo-EM sample preparation, which is obtaining sufficient particle density from dilute or heterogeneous samples. Rather than concentrating samples through additional purification or biochemical manipulation, the affinity grid enriches target molecules directly on the cryo-EM grid. In addition, graphene provides an excellent thin substrate that preserves image quality while allowing chemical functionalization. The resulting grids retained near-atomic resolution and reduced beam-induced particle motion, demonstrating selective capture can be achieved without sacrificing structural quality of target proteins.

The ability to selectively capture target proteins from crude lysates represents an important step toward reducing sample purification requirements. Although additional purification will remain necessary for many applications, selective enrichment directly on the grid may substantially simplify workflows for unstable or low-abundance protein complexes. More broadly, the platform may facilitate structural studies of endogenous protein complexes, membrane proteins, and transient assemblies that remain difficult to purify in sufficient quantities for conventional cryo-EM analysis.

Several limitations should be noted. Capture efficiency depends on the affinity and accessibility of the binding ligand, and optimal linker design may vary among different targets. In addition, affinity capture may introduce preferred orientations for certain proteins, although this effect can often be overcome by data collection strategies such as grid tilting. Future development of diverse affinity ligands, including Fab, nanobodies, and synthetic binders, should further broaden the applicability of this platform toward endogenous structural determination.

In conclusion, we present a graphene-based affinity grid that enables selective enrichment of target proteins while preserving high-resolution cryo-EM imaging. By combining efficient molecular capture with the exceptional imaging properties of graphene, this platform expands the range of samples amenable to cryo-EM analysis and provides a versatile strategy for structural studies of challenging biological samples.

## Methods

### Graphene transfer

EM grids (Quantifoil, Au R2/2 mesh) were treated with UV-ozone for 3 minutes and then positioned on a 3D-printed grid holder submerged in a bath of water. PMMA-coated graphene on copper (ACS Materials, Trivial Transfer Graphene) was floated on water and subsequently lowered onto EM grids (Quantifoil Au R2/2 400 mesh) by slowly removing the water. After transfer, the samples were allowed to dry at room temperature and then baked in an oven at 100 °C for 1 hour. Finally, the PMMA was removed by immersing the EM grids in acetone three times for 30 minutes each at room temperature.

### Functionalization of graphene EM grids

An EM grid coated with monolayer graphene was carefully submerged in a freshly prepared solution of diazonium salt **1** in DMSO in a centrifuge tube. The EM grid was left submerged for 30 minutes and then rinsed by dipping in methanol several times. The grid was dried under a gentle flow of nitrogen.

### Protein expression and purification

EGFP-apoFtn was prepared as described previously by Gupta et al. Briefly, HEK293S GnTIˉ cells were grown in suspension culture and transduced with P2 BacMam virus encoding an EGFP-mouse apoFtn construct, in which the light chain was covalently fused to the heavy chain. Transduced cells were incubated at 37 °C, and 10 mM sodium butyrate was added 12 hours post-transduction. The culture temperature was then reduced to 30 °C. Cells were harvested 96 hours post-transduction by centrifugation and lysed by sonication in Tris-buffered saline (TBS, 20 mM Tris-Cl, pH 8.0, 150 mM NaCl) supplemented with protease inhibitors (1 mM phenylmethylsulfonyl fluoride, PMSF, 0.05 mg/ml aprotinin, 2 μg/ml pepstatin A, and 2 μg/ml leupeptin). The lysate was clarified by centrifugation, and the supernatant was incubated with TALON resin at 4 °C for 1 hour. The resin was washed with 5 column volumes of TBS containing 10 mM imidazole, followed by 10 column volumes of TBS containing 40 mM imidazole. The bound protein was eluted with 5 column volumes of TBS containing 250 mM imidazole. Fractions containing EGFP-apoFtn were pooled, concentrated, and further purified by size-exclusion chromatography (SEC) using a Superose 6 Increase 10/300 GL column (Cytiva) equilibrated in phosphate buffered saline (PBS, 10 mM Na_2_HPO_4_, 1.8 mM KH_2_PO_4_, 137 mM NaCl, 2.7 mM KCl, pH 7.4).

EGFP-β-galactosidase was expressed by transient transfection of tsA201 cells. Briefly, 50 ug of plasmid encoding His-tagged EGFP-β-galactosidase (pEGBacMam-His-tag-EGFP-β-galactosidase) was used to transfect 200 mL of tsA201 (2×10^6^ cells/ml) using 293fectin, and cells were incubated at 37 °C. At 12 hours post-transduction, 10 mM sodium butyrate was added and the temperature was shifted to 30 °C. Cells were harvested 48 hours post-transduction by centrifugation and lysed by sonication. The protein was purified using TALON resin, followed by SEC in buffer containing 25 mM Tris-Cl, pH 8.0, 50 mM NaCl, 2 mM MgCl2 and 1 mM Tris(2-carboxyethyl)phosphine, TCEP. The ligand phenylethyl b-D-thiogalactopyranoside (PETG) was dissolved in 30% methanol to prepare a 50 mM stock solution and added to the purified β-galactosidase at an approximately 250-fold molar excess over the protein concentration used in the experiment.

### Preparation of aGFP-nanobody applied affinity grid

Functionalized grids were fully immersed in a 10 uL droplet of 200 nM TCO-labeled aGFP-nanobody prepared in TBS containing 0.02% glyco-diosgenin, GDN, such that both sides of the grid were exposed to the solution and incubated for 30 minutes in a humidified Petri dish on a silicone rubber pad (Ted Pella, 10524). Following incubation, excess solution on the grids was removed with filter paper, and the grids were washed three times by dipping them into TBS supplemented with 0.02% GDN in a 1.5 mL microcentrifuge tube.

### Sitting-drop method

For the sitting-drop method, 4 uL of sample was applied to the grid and incubated for the indicated duration in a humidified Petri dish on a silicone rubber pad. Following incubation, the grid was washed three times by dipping it into buffer and mounted onto a Vitrobot for plunge-freezing.

### Spin-method

All components of the spin device were cleaned by mild sonication before use. The two O-rings were inspected prior to assembly to ensure they were not worn or damaged. To minimize nonspecific binding of low-concentration or limited-quantity samples to the device surface, the spin device was preincubated with TBS supplemented with 0.02% GDN. After removal of the buffer, a grid preincubated with TCO-labeled aGFP-nanobody was placed at the center of the metal altar (holder), and lid was tightened to 0.05-0.01 Nm using a torque wrench (TorqueVario Handle, Wiha). Sample was then carefully added to avoid displacing grid toward the edge of the holder. The 3D-printed centrifuge adaptor was mounted in an SW31 rotor, and the assembled spin device was placed into the adaptor. Samples were centrifuged at 10,000 rpm for 1 hour.

After centrifugation, excess solution remaining in the chamber was removed before opening the bottom of the device, as the grid could otherwise be lost together with the residual liquid. The bottom was then slowly unscrewed, and the grid was carefully recovered. Recovered grids were washed three times with TBS containing 0.02% GDN and mounted onto a Vitrobot for plunge-freezing. Immediately prior to vitrification, 3.5 uL of buffer was applied to the grid. Typical vitrification conditions were 0 blot force and a blot time of 3.5-4.5 seconds.

### Stir-method

For large-volume incubations (200 uL), a custom-built grid stirrer was used. A self-closing TEM tweezer was used to hold grid and was mounted to a motor rotating at approximately 60 rpm. Grids were incubated in a round-bottom 96-well plate, which was covered with a small box to minimize evaporation during prolonged incubation. A humidifier operated near the stirring setup throughout the incubation.

For small-volume incubations (40 uL), a shaking mixer (ThermoMixer C, Eppendorf) was used. The grid was immersed in buffer in a 1.5 mL microcentrifuge tube and incubated with shaking at 300 rpm.

### Cryo-EM data collection and analysis

Cryo-EM dataset were collected on a 300 keV FEI Titan Krios microscope equipped with a K3 direct electron detector. Micrographs were recorded in super-resolution mode at a nominal magnification of 105,000×, corresponding to a super-resolution pixel size of 0.4135 Å and a calibrated physical pixel size of 0.827 Å. Automated data collection was performed using SerialEM with a 3×3 multi-hole per stage shift and 6 multi-shots per hole. Movies were collected with a defocus range of −0.8 to −2.2 µm. Each movie stack was exposed for 3.1 seconds and dose fractioned into 40 frames per movie, corresponding to a total dose of 40 e− Å−2. For tilted data collection, images were collected using SerialEM with a 2×2 multi-hole per stage shift and 3 multi-shots per hole.

Beam-induced motion was corrected by patch motion correction in cryoSPARC v4.4.1 with a Fourier cropping factor of 1/2, resulting in a final pixel size of 0.827 Å. Contrast transfer function (CTF) parameters were estimated using Patch CTF estimation in CryoSparc. The micrographs were selected by manual curation, and particles were initially picked by using the blob-picker, followed by template-based picking. The initial particles were extracted with a box size of 384 pixels and binned by 2× for subsequent processing. After one round of 2D classification, junk particles were discarded, and the remaining particles were used for ab-initio reconstruction. Selected particles were then re-extracted to unbinned images, and subjected to homogeneous refinement, with O symmetry applied for EGFP-apoFtn, and D2 symmetry applied for EGFP-β-galactosidase.

### Tilt-series data collection

Tilt series were acquired on a Titan Krios4 at PNCC, equipped with a K3 direct electron detector and a BioContinuum HD energy filter. Data were collected using SerialEM with a dose-symmetric tilt scheme, starting at 0° and proceeding from −60° to +60° in 3° increments, for a total of 41 tilts per series. Images were acquired at a nominal magnification of 105kx, corresponding to a physical pixel size of 0.837 Å/pixel, with a total electron dose of 150 e-/Å and a target defocus of −3 or −4 um. Each tilt image was recorded as a movie consisting of 10 frames.

### Tomogram reconstruction

Movies were motion corrected using MotionCor2 without dose weighting and were binned to a pixel size of 2.5 Å. Tomograms were reconstructed in Etomo using patch tracking for tilt-series alignment. For alignment, tilt images were binned by 4. CTF correction was performed using Ctfplotter, and dose weighting was applied within Etomo. The final tomograms were generated at a pixel size of 2.5 or 10 Å and reconstructed using either back-projection or a SIRT-like filter for further analysis.

### Tomogram particle picking

Particle picking was carried out using DeepETPicker, a deep learning-based algorithm optimized for tomographic datasets. It was trained on approximately 350 particles manually picked from a representative tomogram reconstructed with a SIRT-like filter. Particle coordinates (x, y, z) obtained from automated picking were used for subsequent spatial analyses, including 3D scatter plot visualization, clustering, and nearest-neighbor distance measurements. Picked particles were further separated into two layers using a Gaussian Mixture Model (GMM), and plane fitting was performed to quantify interlayer distances. EGFP-β-galactosidase particles were readily recognized by their characteristic diamond-shaped morphology and central cavity, providing visual validation of the automated picking results.

### Capturing EGFP-apoFtn from crude lysate

Mammalian tsA201 cell lysate was prepared at a concentration of 1 × 10⁶ cells/mL by solubilization in TBS buffer containing 2% GDN and 10 ug/mL of DNase I. Purified EGFP-apoFtn was added to the lysate at the indicated concentrations. Control grids were prepared by incubating TZ-graphene grids with 200 nM TCO–PEG9–maleimide and 10 mM cysteine. Grids were incubated with the supplemented lysate at room temperature using either the sitting-drop method for 10 minutes or the stir-method for 60 minutes. For the stir method, each grid was incubated in a microtube containing 40 μL of sample.

## Acknowledgements

A portion of this research was supported by NIH Grant R24GM154185 and performed at the Pacific Northwest Center for Cryo-EM (PNCC) with assistance from Janette Myers.

## Funding

This work was supported by NIH grant R21GM154202 (E.G. and M.H.). E.G. is an investigator of the Howard Hughes Medical Institute and gratefully acknowledges the support of Bernard and Jennifer LaCroute.

## Author Contributions

H.J., R.G., M.H. and E.G. designed experiments; H.J., R.G. and C.Y. carried out experiments; H.J., R.G., M.H. and E.G. wrote and edited the manuscript.

## Competing Interests

The authors declare that they have no competing interests.

## Data and Materials Availability

All methods and cryo-EM data sets are available from the authors.

## Notes

### Competing Interest Statement

The authors have declared no competing interest.

